# PA-ConST: Predictability-Aware Gradient Gating and Mean-Decorrelated Localized Conformal Calibration for Virtual Spatial Transcriptomics

**DOI:** 10.64898/2026.12.25.776771

**Authors:** Yuan Cao, Xinyu Chen, Yinan Yan, Hui Tao, Juan Wei, Fangyu Wang

## Abstract

**Motivation:** Predicting spatially resolved gene expression directly from routine hematoxylin and eosin (H&E) histology images, known as virtual spatial transcriptomics (vST), enables scalable molecular mapping across archived clinical tissue. However, two structural barriers limit quantitative reliability. At training time, information-theoretic diagnostics via the Expression Predictability Score (EPS) have shown that many transcripts lack morphological predictability from H&E staining, yet multi-task predictors uniformly fit thousands of genes through shared encoders, inducing cross-gene negative transfer. At inference time, recent benchmarking demonstrated that conventional probabilistic uncertainty estimators (Gaussian NLL, MC dropout, deep ensembles) are largely redundant with predicted mean expression and fail under domain shift.

**Results:** We introduce **PA-ConST**, a closed-loop framework combining leak-free training-fold GMRF-EPS estimation, straight-through EPS gradient gating (**Module A**), unified detached-aleatoric and pathology-manifold out-of-distribution (OOD) risk scoring (**Module B**), and morphology-localized weighted conformal calibration (**Module C**). Evaluated across 61 whole-slide H&E–ST sections from 25 cancer patients (48,436 spatial spots) spanning three organs and two platforms—**HER2ST** breast ST (8 patients/36 slides), **cSCC** skin ST (4 patients/12 slides), **Wu2021** breast 10x Visium (6 patients/6 slides), and **Valdeolivas2024** primary colorectal cancer (CRC) 10x Visium (7 patients/7 slides)—under strict patient-level Leave-One-Patient-Out cross-validation with disjoint calibration patients: (i) scaling from ResNet50 to the 460M-tile pathology foundation model Phikon-v2 elevates high-EPS quartile (Q4) cross-patient Pearson *r* across all cohorts (reaching Top-50 *r* = 0.406 on CRC Visium) while low-EPS (Q1) genes saturate; (ii) shared-encoder Q4-vs-Q1 gradient cosine similarity turns negative across all three organs (−0.185 HER2ST, −0.465 cSCC, −0.146 CRC Visium), and PA-ConST gating acts as a general plug-in delivering statistically significant Q4 gains across 3 random seeds at 3,000 HVGs (*p* = 4.1 × 10^*−*4^ to 3.7 × 10^*−*25^ over uniform SpatialGAT, including CRC Top-50 +0.022 and *p* = 2.6 × 10^*−*7^; *p* = 2.4 × 10^*−*8^ to 2.7 × 10^*−*62^ on BLEEP; and *p* = 1.4 × 10^*−*6^ to 3.1 × 10^*−*15^ on HisToGene-style Spatial Transformer); (iii) PA-ConST achieves the lowest Winkler interval score across all four cohorts at 90% target coverage (HER2ST 4.053, cSCC 4.681, Visium BRCA 3.184, Visium CRC 3.268), top CRC unexpected-error AUROC (0.656), and safe coverage across three severe domain shifts: Breast→Skin ST (×2.29 OOD: 95.1% vs. 88.3% NLL), ST→Visium Breast (×2.39 OOD: 96.3% vs. 84.5% NLL), and Breast→CRC Visium (×3.74 OOD: 98.1% coverage and 0.653 AUROC vs. 83.4% and 0.549 for NLL); (iv) filtering unreliable predictions across pathologist-annotated breast and colorectal slides reduces tumor-vs-non-tumor DE FDR from 68.2% to 44.1%–46.7% (HER2ST) and from 49.3% to 41.5%–41.9% (CRC Visium, lifting DE F1 from 0.570 to 0.623–0.631), running in *<* 10 s and *<* 0.28 GB GPU VRAM per fold.

**Availability and implementation:** The `pa_const` Python package, unit tests, and quickstart tutorial are openly available at https://github.com/Jiangchen001/PA-ConST and permanently archived on Zenodo (https://doi.org/10.5281/zenodo.25609453).

## 1 Introduction

Spatial transcriptomics (ST) maps transcriptome-wide gene expression within intact tissue morphology, yet sequencing cost restricts clinical cohort scale. Virtual spatial transcriptomics (vST) predicts spatially resolved expression from routine H&E whole-slide images (WSIs) using pathology foundation models such as Phikon-v2 [Filiot et al., 2024] and standardized benchmarks such as HEST-1k [Jaume et al., 2024], alongside specialized architectures including BLEEP [Xie et al., 2023] and HisToGene [Pang et al., 2021].

Two fundamental bottlenecks nevertheless impede trustworthy biological inference from vST. First, Xia et al. [2025b] introduced the Expression Predictability Score (EPS) via a Gaussian Markov Random Field (GMRF) on image-embedding graphs, proving that a substantial fraction of genes have near-zero mutual information with H&E morphology. Existing multi-task vST pipelines ignore this ceiling during training, forcing shared encoders to fit noise-dominated transcripts alongside predictable biomarkers. Second, although conformal inference has improved scRNA-seq-to-ST imputation (**TISSUE**; Sun et al., 2024), Batique et al. [2026] showed that conventional probabilistic uncertainty estimators in H&E-based vST are largely redundant with predicted mean expression and poorly flag unexpected errors in unseen patients.

We present **PA-ConST** (Fig. 1), which converts leak-free training-fold EPS into an active training gate and pairs it with mean-decorrelated OOD-aleatoric risk scoring and morphology-localized weighted conformal prediction [Tibshirani et al., 2019].

**Figure 1:**
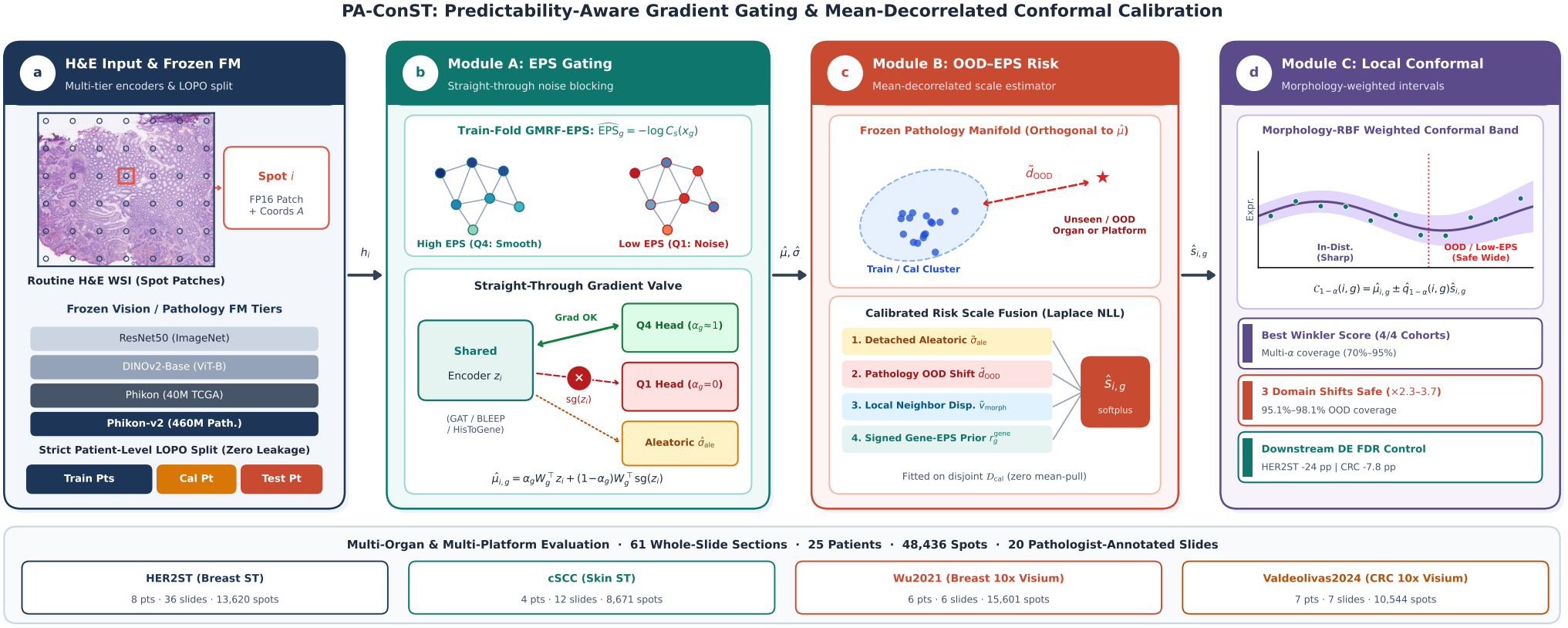
Overview of PA-ConST. Leak-free training-fold GMRF-EPS drives straight-through gradient gating (Module A), protecting shared visual-spatial encoders from low-EPS noise while training a detached aleatoric head. At inference, Module B fuses aleatoric spread, frozen pathology-manifold OOD shift, local neighbor dispersion, and EPS prior into a mean-decorrelated risk scale calibrated via morphology-localized conformal weighting on disjoint calibration patients (Module C).

## 2 Materials and Methods

### 2.1 Multi-Organ Cohorts and Strict Anti-Leakage Splits

We benchmarked across four public multi-patient human cancer cohorts spanning three organs and two sequencing platforms (61 slides, 25 patients, 48,436 spots; 20 pathologist-annotated slides): (1) **HER2ST** [Andersson et al., 2021]: 36 ST sections across 8 HER2+ breast cancer patients (13,620 spots; 7 slides with board-certified pathologist labels; strictly verified raw `HE/` images excluding annotated overlays); (2) **cSCC** [Ji et al., 2020]: 12 ST sections across 4 cutaneous squamous cell carcinoma patients (8,671 spots); (3) **Wu2021 Visium_BRCA** [Wu et al., 2021]: 6 high-density 55 *µ*m 10x Visium breast cancer patients (15,601 spots; pathologist annotations on all 6 slides); and (4) **Valdeolivas2024 Visium_CRC** [Valdeolivas et al., 2024]: 7 primary human colorectal cancer patients profiled by 10x Visium (10,544 spots; board-certified pathologist spot annotations on all 7 slides, with 6 tumor-containing resections supporting tumor-vs-non-tumor differential expression validation). For both Visium cohorts, coordinates were strictly mapped to clean Space Ranger `tissue_hires_image.png` via `tissue_hires_scalef` with automated coordinate-bound and embedding-uniqueness assertions.

Counts were library-size normalized to 10^4^ per spot and log(1 + *x*) transformed. Across all cohorts, we enforced strict **Leave-One-Patient-Out (LOPO)** cross-validation with a disjoint held-out calibration patient per fold (verified programmatically via unit tests). No test-patient expression or morphology entered EPS estimation, OOD fitting, or conformal calibration.

### 2.2 Frozen Multi-Tier Encoders and Leak-Free EPS

Each spot patch was encoded in FP16 on an NVIDIA RTX 4070 Laptop GPU across four open-weights foundation tiers: ResNet50 (ImageNet), DINOv2-Base, Phikon (40M TCGA pathology tiles), and Phikon-v2 (460M pathology tiles; primary encoder). Following Xia et al. [2025b], within each training slide *s* ∈ *D*_train_, we build a directed *k*-NN graph (*k* = 10) on L2-normalized embeddings *h*_*i*_ and compute closed-form GMRF graph-Laplacian predictability:

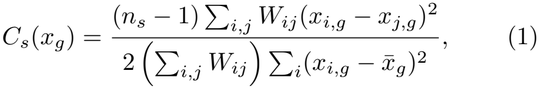

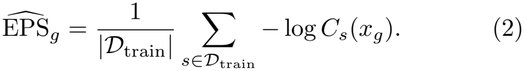

### 2.3 Module A: Straight-Through EPS Gradient Gating

Let 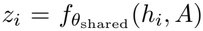 denote the shared adapter representation (Spatial-GAT, MLP, or HisToGene-style Spatial Transformer). Using a training-fold predictability gate *α*_*g*_ ∈ [0, 1] (`HybridStop`: zero below the quantile cutoff *τ*, sigmoid-weighted above), we compute:

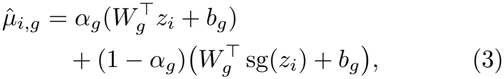

where sg(·) is stop-gradient. Forward predictions are identical to standard regression for all *G* genes and every linear head *W*_*g*_ receives unscaled gradients, while gradients into *θ*_shared_ are gated by *α*_*g*_, blocking noise-gene interference. A detached aleatoric head predicts log 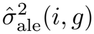 from sg(*z*_*i*_) under Gaussian NLL with zero backward interference on *z*_*i*_.

### 2.4 Modules B & C: Unified OOD-EPS Risk and Localized Conformal Calibration

To overcome mean-redundant variance [Batique et al., 2026], Module B fuses four standardized signals: detached aleatoric spread 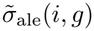, frozen pathology-manifold OOD shift 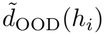 (*k*-NN cosine distance plus Ledoit–Wolf PCA-Mahalanobis distance, strictly orthogonal to 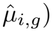), local morphological neighbor residual dispersion 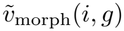, and gene EPS prior 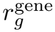 via:

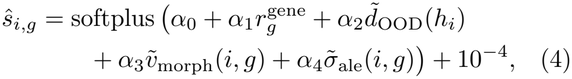

with *α* fitted on D_cal_ by regularized Laplace NLL.

Module C computes calibration nonconformity scores 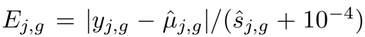 on disjoint calibration patients and weights them via a Gaussian RBF kernel 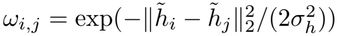 to obtain locally adaptive finite-sample intervals across *α* ∈ {0.05, 0.10, 0.20, 0.30}:

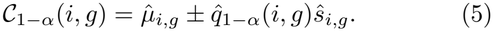

## 3 Results

### 3.1 Foundation-Model Scaling Ceiling Across Three Organs

Across all four cohorts, upgrading ResNet50 to Phikon-v2 monotonically increases training-fold GMRF-EPS (HER2ST 0.067 → 0.079; cSCC 0.090 → 0.111; Visium BRCA 0.089 → 0.131; Visium CRC 0.095 → 0.126) and lifts Q4 cross-patient PCC (HER2ST Ridge +25.0%, 0.1378 → 0.1722; cSCC SpatialGAT +31.5%, 0.1491 → 0.1960; Visium BRCA Ridge +114.1%, 0.0347 → 0.0743; Visium CRC SpatialGAT +8.9%, 0.1547 → 0.1685, Ridge Q4 0.1758 and Top-50 0.4062), whereas Q1 transcripts remain flat (+0.0028 on HER2ST Ridge; +0.0042 on CRC Ridge; Fig. 2a).

**Figure 2:**
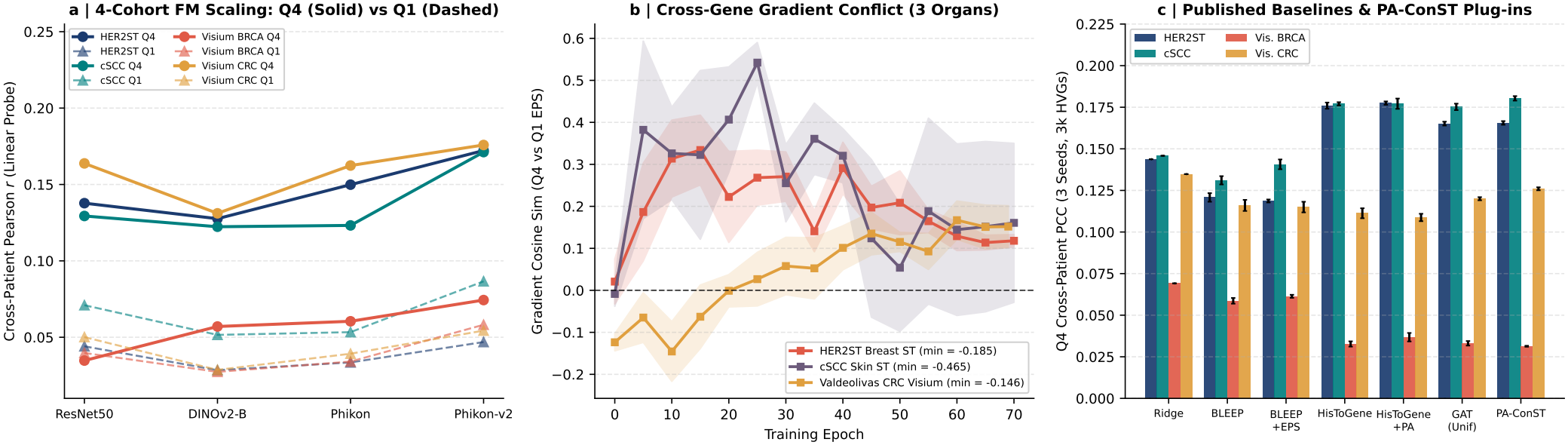
Scaling ceiling, gradient conflict, and 3-seed published baseline benchmark across four cohorts. (a) Q4 vs. Q1 cross-patient Pearson *r* across four encoder tiers and four cohorts. (b) Shared-encoder gradient cosine similarity between Q4 and Q1 genes reaches *−*0.185 (HER2ST breast ST), *−*0.465 (cSCC skin ST), and *−*0.146 (Valdeolivas2024 CRC 10x Visium). (c) 3-seed Q4 PCC at 3,000 HVGs comparing Ridge, BLEEP, HisToGene-style Spatial Transformer, SpatialGAT, and PA-ConST
EPS plug-ins

### 3.2 Gradient Conflict and 3-Seed Published Baseline Gains

Direct gradient tracking confirms negative cosine similarity between Q4 and Q1 shared-encoder gradients across all three organs (minimum −0.1851 on HER2ST, −0.4647 on cSCC, and −0.1455 on Visium CRC; Fig. 2b). Across 3 random seeds (42, 123, 2026) at 1,000 and 3,000 HVGs (Table 1, Fig. 2c), PA-ConST gating delivers consistent plug-in gains as gene panels expand:

**Table 1.** 3-seed Q4 and Top-50 cross-patient PCC at 3,000 HVGs (mean *±* SD across seeds) with one-sided paired Wilcoxon *p*-values (seed 42) shown where 3-seed Q4 means improve over base architectures.

| Cohort | Method | Q4 PCC | Top-50 PCC | Plug-in *p* |
|---|---|---|---|---|
| HER2ST | Ridge | 0.1437 | 0.3431 | – |
|  | BLEEP | 0.1208 ± 0.0026 | 0.3048 ± 0.0025 | – |
|  | HisToGene / **+PA** | 0.1760/**0.1775** | 0.3867/**0.3874** | 3.1 × 10<sup>−15</sup> |
|  | SpatialGAT (Unif) | 0.1652 ± 0.0012 | 0.3747 ± 0.0016 | – |
|  | **PA-ConST (Hybrid)** | **0.1656 ± 0.0011** | **0.3757 ± 0.0013** | 4.1 × 10<sup>−4</sup> |
| cSCC | Ridge | 0.1458 | 0.3201 | – |
|  | BLEEP / **+EPS** | 0.1311/**0.1407** | 0.2940/**0.3053** | 2.7 × 10<sup>−62</sup> |
|  | MLP / **+PA** | 0.1727/**0.1754** | 0.3375/**0.3413** | 3.7 × 10<sup>−36</sup> |
|  | SpatialGAT (Unif) | 0.1752 ± 0.0019 | 0.3401 ± 0.0023 | – |
|  | **PA-ConST (Hybrid)** | **0.1803 ± 0.0014** | **0.3491 ± 0.0023** | 3.7 × 10<sup>−25</sup> |
| Vis. BRCA | Ridge | **0.0691** | **0.2756** | – |
|  | BLEEP / **+EPS** | 0.0586/**0.0614** | 0.2348/**0.2389** | 2.4 × 10<sup>−8</sup> |
|  | HisToGene / **+PA** | 0.0327/**0.0368** | 0.2544/**0.2618** | 1.4 × 10<sup>−6</sup> |
| Vis. CRC | Ridge | **0.1348** | **0.4210** | – |
|  | BLEEP / **+EPS** | 0.1160/0.1150 | 0.3777/0.3650 | – |
|  | HisToGene / **+PA** | 0.1113/0.1087 | 0.3973/**0.4065** | – |
|  | SpatialGAT (Unif) | 0.1200 ± 0.0009 | 0.3923 ± 0.0012 | – |
|  | **PA-ConST (Hybrid)** | **0.1260 ± 0.0009** | **0.4145 ± 0.0011** | 2.6 × 10<sup>−7</sup> |

- On **HER2ST, cSCC**, and **Valdeolivas2024 Visium CRC** at 3,000 HVGs, `PA-ConST_HybridStop` significantly outperforms uniform SpatialGAT on Q4 genes (HER2ST: *p* = 4.11 × 10^*−*4^; cSCC: *p* = 3.72 × 10^*−*25^, Top-50 +0.0090; **Visium CRC**: Q4 0.1200 → 0.1260, Top-50 0.3923 → 0.4145 [+0.0222], *p* = 2.60 × 10^*−*7^) and strongly outperforms both BLEEP (*p* = 4.09 × 10^*−*58^ on CRC; *p <* 10^*−*100^ on HER2ST/cSCC) and HisToGene (*p* = 1.02 × 10^*−*58^ on CRC). Notably, CRC gains intensify from 1,000 to 3,000 HVGs as the proportion of low-EPS transcripts grows.
- Plugging EPS gating into **HisToGene-style Spatial Transformer** yields significant Q4 gains at 3,000 HVGs on HER2ST (Top-50 0.3874, *p* = 3.12 × 10^*−*15^) and Visium BRCA (*p* = 1.42 × 10^*−*6^), while lifting CRC Top-50 PCC (0.3973 → 0.4065).
- Plugging EPS weighting into **BLEEP** significantly elevates Q4 PCC on cSCC (3k: *p* = 2.65 × 10^*−*62^), Visium BRCA (3k: *p* = 2.41 × 10^*−*8^), and Visium CRC at 1,000 HVGs (*p* = 2.23×10^*−*24^; at 3,000 HVGs, seed-42 gains [0.1129 → 0.1179, *p* = 3.63 × 10^*−*9^] exhibit higher multi-seed retrieval variance on small-patient cohorts). On heterogeneous small-patient Visium cohorts (*N* = 4–5 training slides per fold), strongly regularized linear Ridge remains highly competitive on raw mean PCC, motivating PA-ConST’s architecture-agnostic design that pairs seamlessly with either linear or deep predictors.

### 3.3 Mean-Decorrelated Uncertainty, TISSUE Comparison, and Multi-*α* Calibration

Table 2 and Fig. 3 compare PA-ConST against Gaussian NLL, MC Dropout, 5× Deep Ensembles, uniform SplitCP, and TISSUE [Sun et al., 2024] across all four cohorts. Separating raw risk scale *ŝ*_*i,g*_ from per-gene conformal width *W*_*i,g*_ clarifies mean-redundancy behavior: PA-ConST achieves the **lowest Winkler interval score across all four cohorts** (HER2ST 4.053 vs. 4.243 NLL and 4.285 TISSUE; cSCC 4.681 vs. 5.158 and 4.813; Visium_BRCA 3.184 vs. 3.217 and 3.641; **Visium_CRC 3.268** vs. 3.301 and 3.758) and sharpest MPIW in every cohort. On HER2ST, *ŝ*_*i,g*_ exhibits the lowest mean–uncertainty coupling (0.1428) while LocalCP achieves top unexpected-error AUROC (0.5979). On **Visium_CRC**, *ŝ*_*i,g*_ achieves the highest unexpected-error AUROC (0.6562 vs. 0.6548 NLL and 0.5984 TISSUE) with strong positive spot-level partial error correlation (+0.1877 vs. −0.0219 for TISSUE). Multi-*α* calibration curves across *α* ∈ {0.05, 0.10, 0.20, 0.30} verify monotonic coverage tracking across ST and CRC 10x Visium (Fig. S1a–b).

**Table 2.** Uncertainty and 90% conformal calibration across all four cohorts (HER2ST, cSCC, Wu2021 Visium BRCA, Valdeolivas2024 Visium CRC).

| Cohort | Method | Coupling↓ | Unexp. AUROC↑ | Spot Part.↑ | Cov. | MPIW↓ | Winkler↓ |
|---|---|---|---|---|---|---|---|
| HER2ST | Gaussian NLL | 0.1477 | 0.5878 | **0.1639** | 0.862 | 3.034 | 4.243 |
|  | TISSUE (NM'24) | 0.2914 | 0.5610 | 0.0075 | **0.895** | 3.246 | 4.285 |
|  | PA-ConST (Scale *ŝ*) | **0.1428** | 0.5970 | 0.1462 | 0.874 | **2.899** | **4.053** |
|  | **PA-ConST (LocalCP)** | 0.2749 | **0.5979** | 0.1520 | 0.874 | **2.899** | **4.053** |
| cSCC | Gaussian NLL | **0.2807** | **0.6061** | 0.1021 | 0.878 | 3.844 | 5.158 |
|  | TISSUE (NM'24) | 0.4867 | 0.5355 | −0.0498 | **0.895** | 3.510 | 4.813 |
|  | PA-ConST (Scale *ŝ*) | 0.4574 | 0.5994 | 0.1395 | 0.872 | **3.225** | **4.681** |
|  | **PA-ConST (LocalCP)** | 0.3926 | 0.5910 | **0.1529** | 0.872 | **3.225** | **4.681** |
| Vis. BRCA | Gaussian NLL | 0.2514 | **0.6406** | −0.0520 | 0.890 | 2.483 | 3.217 |
|  | TISSUE (NM'24) | **0.2033** | 0.5651 | −0.0404 | **0.897** | 2.889 | 3.641 |
|  | PA-ConST (Scale *ŝ*) | 0.2682 | 0.6291 | 0.0401 | 0.879 | **2.400** | **3.184** |
|  | **PA-ConST (LocalCP)** | 0.3643 | 0.6240 | **0.0437** | 0.879 | **2.400** | **3.184** |
| Vis. CRC | Gaussian NLL | 0.2160 | 0.6548 | **0.1950** | 0.842 | 2.257 | 3.301 |
|  | TISSUE (NM'24) | **0.1290** | 0.5984 | −0.0219 | **0.871** | 2.699 | 3.758 |
|  | PA-ConST (Scale *ŝ*) | 0.2233 | **0.6562** | 0.1848 | 0.847 | **2.249** | **3.268** |
|  | **PA-ConST (LocalCP)** | 0.3076 | 0.6456 | 0.1877 | 0.847 | **2.249** | **3.268** |

**Figure 3:**
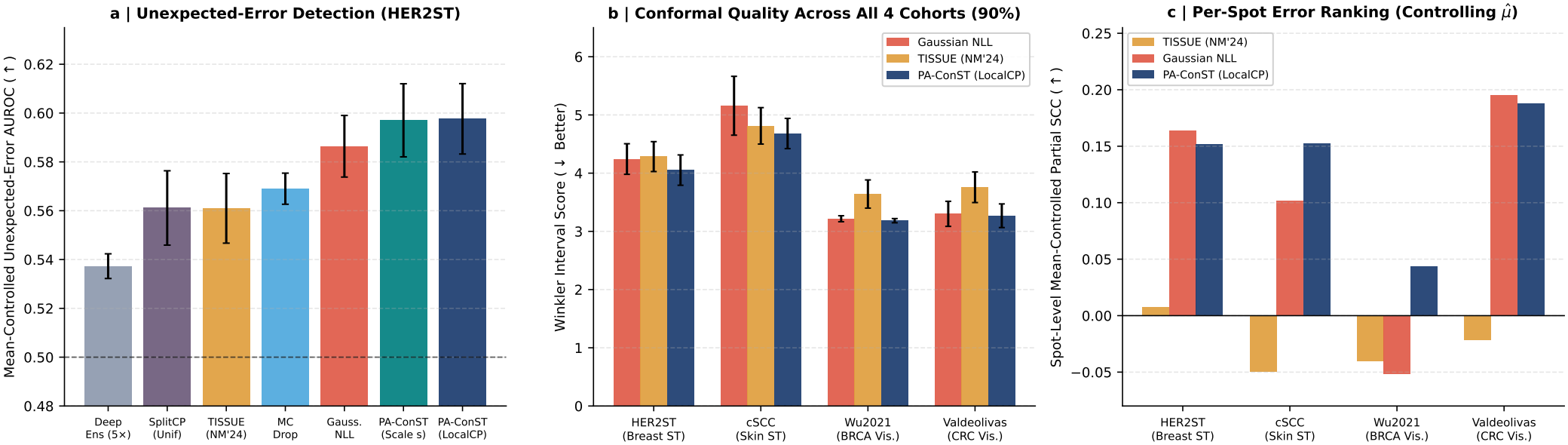
Mean-decorrelated uncertainty and conformal quality across four cohorts. (a) Unexpected-error detection AUROC after controlling predicted mean 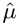 on HER2ST. (b) Winkler interval score (90% target; lower is better) comparing Gaussian NLL, TISSUE, and PA-ConST across HER2ST, cSCC, Wu2021 Visium BRCA, and Valdeolivas2024 Visium CRC. (c) Spot-level mean-controlled partial error correlation across all four cohorts.

### 3.4 Cross-Organ and Cross-Platform Domain Shift Resilience

We evaluated three distinct real-world distribution shifts (Fig. 4): frozen pathology-manifold OOD distance surges by ×2.29 from Breast to Skin (legacy ST), ×2.39 from legacy ST to 10x Visium (within breast), and ×3.74 from Breast 10x Visium to Colorectal Cancer 10x Visium (same-platform cross-organ shift). Across all three shifts, Gaussian NLL systematically under-covers and loses error discrimination: on Breast→Skin (88.3% cov, 0.504 AUROC), on ST→Visium (84.5% cov, raw error SCC −0.062), and most acutely on **Breast**→**CRC Visium** (83.4% cov, 0.549 AUROC, spot partial SCC −0.176). Uniform SplitCP also under-covers on Breast→CRC (85.7%) and TISSUE under-covers on ST→Visium (86.4%). In contrast, PA-ConST automatically expands intervals in proportion to frozen-FM OOD distance, maintaining safe coverage across all three shifts (**95.1%, 96.3%**, and **98.1%**), reaching top unexpected-error AUROC on Breast→Skin (0.545) and **Breast**→**CRC Visium** (0.653, +0.103 over NLL, with spot partial SCC jumping from −0.176 to +0.302).

**Figure 4:**
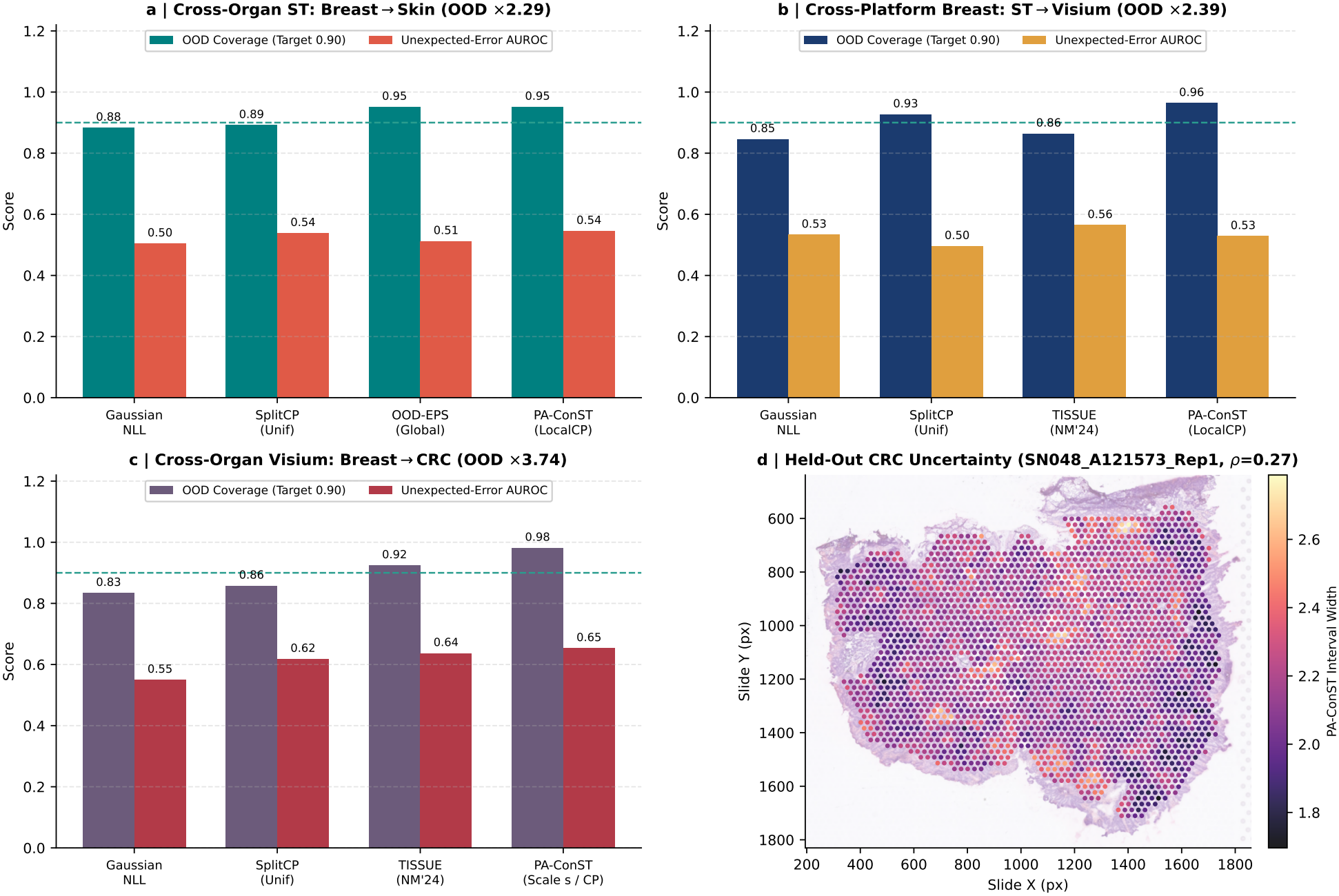
Cross-organ and cross-platform domain shift resilience and CRC spatial uncertainty. (a) HER2ST Breast *→* cSCC Skin ST (*×*2.29 OOD shift). (b) HER2ST ST *→* Wu2021 Breast 10x Visium (*×*2.39 OOD shift). (c) Wu2021 Breast *→* Valdeolivas2024 Colorectal Cancer 10x Visium (*×*3.74 OOD shift). (d) Held-out primary CRC slide `SN048_A121573_Rep1` spatial uncertainty overlaid on H&E (*ρ* = 0.27, *p* = 3.0 *×* 10^*−*39^).

On held-out primary CRC slide `SN048_A121573_Rep1` (2,203 spots), PA-ConST spatial interval width significantly tracks real spot-wise prediction error (*ρ* = 0.274, *p* = 3.0 × 10^*−*39^; Fig. 4d).

### 3.5 Downstream Pathologist Biology and Computational Scalability

Across all three pathologist-annotated cohorts (Fig. 5), predictability- and uncertainty-aware gene filtering substantially curtails false discoveries in downstream tumor-vs-non-tumor differential expression (DE):

- On **HER2ST** (7 breast ST slides), filtering to top-25% predictable/confident genes cuts DE FDR from 68.2% to **44.1% (EPS) / 46.7% (PA-ConST Joint)**, lifting DE F1 from 0.437 to 0.674*/*0.647, while top-50% filtering increases spatial clustering agreement with pathologist regions (ARI 0.272 → 0.287, NMI 0.343 → 0.356).
- On **Valdeolivas2024 Visium_CRC** (7 annotated slides; 6 tumor+non-tumor DE-valid slides), top-25% filtering reduces tumor-vs-non-tumor DE FDR from 49.3% to **41.5% (EPS) / 41.9% (PA-ConST Joint)**, raising DE precision (0.508 → 0.585*/*0.581) and **DE F1 (**0.570 → 0.631*/*0.623) while improving spatial clustering ARI (0.129 → 0.134).
- On **Wu2021 Visium_BRCA** (6 slides), PA-ConST Joint filtering outperforms EPS-only filtering on both DE precision (0.505 vs. 0.496 at top-50%; 0.463 vs. 0.453 at top-25%) and DE F1 (0.554 vs. 0.547).

**Figure 5:**
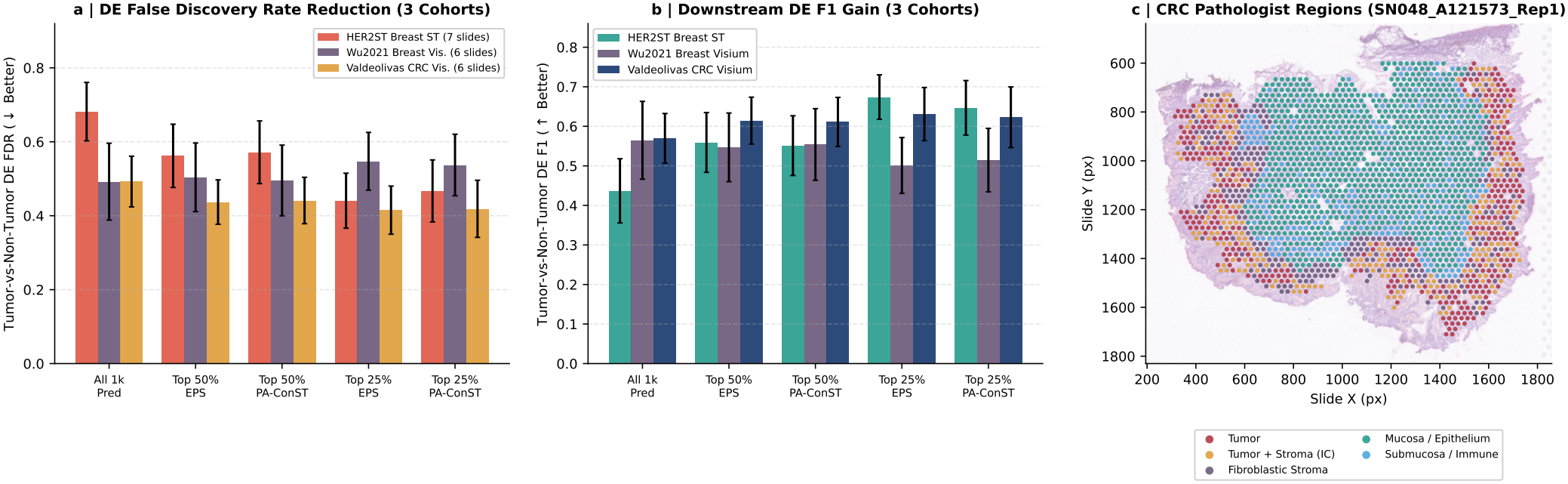
Downstream spatial biology validation across three pathologist-annotated cohorts (20 slides). (a) Tumor-vs-non-tumor DE FDR across HER2ST Breast ST (7 slides), Wu2021 Breast Visium (6 slides), and Valdeolivas2024 Colorectal Visium (6 tumor-bearing slides). (b) Tumor-vs-non-tumor DE F1 improvement across all three annotated cohorts. (c) Board-certified pathologist tissue regions overlaid on held-out primary CRC H&E slide SN048_A121573_Rep1.

Profiling on an 8 GB RTX 4070 Laptop GPU confirms high scalability across all four cohorts (Fig. S1c): closed-form train-fold GMRF-EPS takes **0.36–1.23 s**; Module A training (70 epochs) takes **1.21–6.27 s** with peak VRAM **159–271 MB** (3.5–4.2× faster than 5× Deep Ensembles); and Module B+C calibration takes **4.43–8.78 s** even on dense 10x Visium slides.

## 4 Discussion

PA-ConST bridges information-theoretic predictability bounds [Xia et al., 2025b] with distribution-free, mean-decorrelated uncertainty quantification [Batique et al., 2026, Sun et al., 2024] across breast, skin, and gastrointestinal (colorectal) cancers spanning legacy ST and 10x Visium platforms. Future work will extend PA-ConST to subcellular Xenium and Visium HD gastrointestinal atlases and integrate predictability-calibrated virtual ST with disentangled spatial embeddings (**DECIPHER**; Xia et al., 2025a), slice-level phenotype discovery (**PASSAGE**; Guo et al., 2025), and causal perturbation engines (**CASCADE**; Cao et al., 2025).

## Author contributions

Yuan Cao conceived the study, designed and implemented the PA-ConST framework, performed all computational benchmarks and statistical analyses, and drafted the manuscript. Xinyu Chen, Yinan Yan, and Hui Tao contributed to cohort curation, pathological interpretation, and manuscript revision. Juan Wei and Fangyu Wang supervised the project, provided clinical-pathological guidance, and critically revised the manuscript. All authors read and approved the final manuscript.

## Supplementary data

Supplementary Figure S1 (multi-*α* calibration curves across HER2ST breast ST and Valdeolivas2024 colorectal 10x Visium, plus RTX 4070 wall-clock runtime and peak GPU VRAM profiling across all four cohorts) and complete per-fold result tables are available as Supplementary Data.

## Conflict of interest

None declared.

## Funding

This study was supported by the National Natural Science Foundation of China (No. 82570623).

## Data and code availability

All datasets analyzed in this study are publicly available: HER2ST via Zenodo (https://doi.org/10.5281/zenodo.4751624), cSCC via NCBI GEO (`GSE144240`), Wu2021 10x Visium breast cancer via Zenodo (https://doi.org/10.5281/zenodo.4739739), and Valdeolivas2024 10x Visium primary colorectal cancer via Zenodo (https://doi.org/10.5281/zenodo.7739700). All foundation models (`ResNet50`, `DINOv2-Base`, `Phikon`, `Phikon-v2`) are open-weights models on Hugging Face / `timm`. Source code, unit tests, and quick-start tutorial for `pa_const` (v1.0.0) are openly available on GitHub (https://github.com/Jiangchen001/PA-ConST) and permanently archived on Zenodo (https://doi.org/10.5281/zenodo.25609453).

## Notes

https://github.com/Jiangchen001/PA-ConST

https://doi.org/10.5281/zenodo.25609453

https://doi.org/10.5281/zenodo.4751624

https://www.ncbi.nlm.nih.gov/geo/query/acc.cgi?acc=GSE144240

https://doi.org/10.5281/zenodo.4739739

https://doi.org/10.5281/zenodo.7739700

### Competing Interest Statement

The authors have declared no competing interest.

