## Supplementary Data (Figure S1 and Tables S1-S3) for "PA-ConST: Predictability-Aware Gradient Gating and Mean-Decorrelated Localized Conformal Calibration for Virtual Spatial Transcriptomics"


Code: https://github.com/Jiangchen001/PA-ConST — Zenodo Archive: https://doi.org/10.5281/zenodo.25609453

### Supplementary Figure

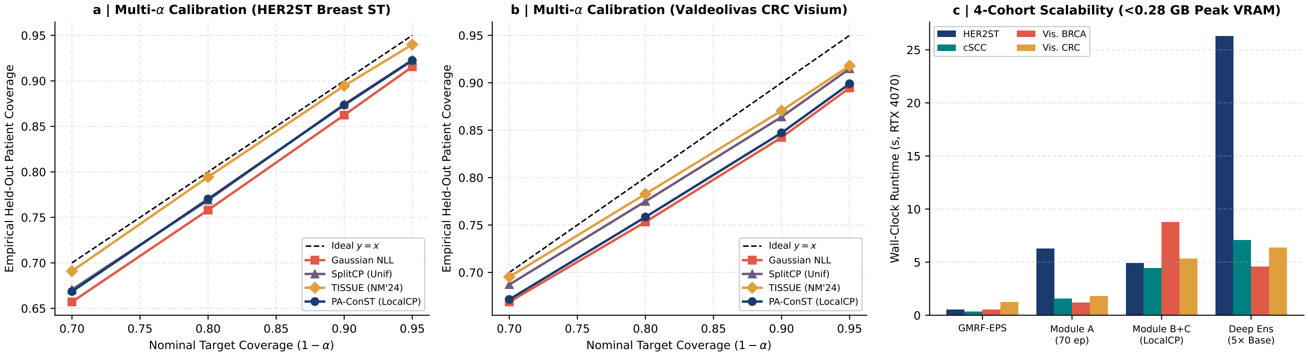


**Figure S1: Multi-$\alpha$ conformal calibration and 4-cohort computational scalability.** (a) Empirical held-out patient coverage across four nominal target levels ($1 - \alpha \in \{0.70, 0.80, 0.90, 0.95\}$) on HER2ST breast ST (8 patients, 36 slides). (b) Multi-$\alpha$ calibration curves on Valdeolivas2024 primary colorectal cancer 10x Visium (7 patients, 7 slides). (c) Single-fold wall-clock runtime (seconds) on an 8 GB NVIDIA RTX 4070 Laptop GPU across all four cohorts (peak GPU VRAM 159–271 MB; 3.5–4.2× faster than 5× Deep Ensembles).

### Supplementary Tables

**Table S1: Foundation-model scaling ceiling across all four cohorts (Ridge linear probe, 1,000 HVGs, strict patient-level LOPO CV).** Upgrading from ImageNet ResNet50 to the 460M-tile pathology foundation model Phikon-v2 consistently increases training-fold GMRF-EPS and high-EPS quartile (Q4) / Top-50 cross-patient Pearson $r$, whereas low-EPS quartile (Q1) transcripts saturate.

| Cohort | Encoder Tier | Mean EPS (Train) | Q1 PCC | Q4 PCC | Top-50 PCC |
|---|---|---|---|---|---|
| HER2ST (Breast ST) | ResNet50 (ImageNet) | 0.0674 | 0.0441 | 0.1378 | 0.2801 |
| | DINOv2-Base (ViT-B) | 0.0690 | 0.0284 | 0.1276 | 0.2585 |
| | Phikon (40M TCGA) | 0.0764 | 0.0335 | 0.1499 | 0.2957 |
| | **Phikon-v2 (460M Path.)** | **0.0786** | 0.0469 | **0.1722** | **0.3314** |
| cSCC (Skin ST) | ResNet50 (ImageNet) | 0.0896 | 0.0710 | 0.1294 | 0.2911 |
| | DINOv2-Base (ViT-B) | 0.0950 | 0.0516 | 0.1223 | 0.2407 |
| | Phikon (40M TCGA) | 0.1124 | 0.0533 | 0.1232 | 0.2499 |
| | **Phikon-v2 (460M Path.)** | 0.1109 | 0.0866 | **0.1712** | **0.3156** |
| Wu2021 (Breast 10x Visium) | ResNet50 (ImageNet) | 0.0893 | 0.0397 | 0.0347 | 0.2045 |
| | DINOv2-Base (ViT-B) | 0.1007 | 0.0273 | 0.0570 | 0.1832 |
| | Phikon (40M TCGA) | 0.1366 | 0.0341 | 0.0604 | 0.2155 |
| | **Phikon-v2 (460M Path.)** | 0.1308 | 0.0582 | **0.0743** | **0.2599** |
| Valdeolivas2024 (CRC 10x Visium) | ResNet50 (ImageNet) | 0.0951 | 0.0501 | 0.1638 | 0.3908 |
| | DINOv2-Base (ViT-B) | 0.1120 | 0.0286 | 0.1311 | 0.3379 |
| | Phikon (40M TCGA) | 0.1246 | 0.0392 | 0.1624 | 0.3796 |
| | **Phikon-v2 (460M Path.)** | **0.1262** | 0.0543 | **0.1758** | **0.4062** |

**Table S2: Quantitative evaluation under three real-world distribution shifts (90% nominal target coverage, 500 shared genes).** Frozen pathology-manifold OOD distance surges by $\times 2.29$ (Breast→Skin ST), $\times 2.39$ (ST→Visium Breast), and $\times 3.74$ (Breast→CRC Visium). PA-ConST maintains safe coverage ($\geq 95\%$) across all three shifts while conventional Gaussian NLL systematically under-covers.

| Domain Shift (OOD Ratio) | Method | Coverage | MPIW | Winkler | Unexp. AUROC↑ | Spot Part. SCC↑ |
|---|---|---|---|---|---|---|
| Breast→Skin ST<br>(HER2ST→cSCC, $\times 2.29$) | Gaussian NLL | 0.8827 | 3.755 | 5.223 | 0.5040 | 0.0686 |
| | SplitCP (Uniform) | 0.8912 | 3.590 | 4.699 | 0.5380 | – |
| | OOD-EPS (GlobalCP) | 0.9509 | 4.488 | 5.078 | 0.5116 | 0.1348 |
| | **PA-ConST (LocalCP)** | **0.9510** | 4.487 | 5.073 | **0.5448** | **0.1424** |
| Legacy ST→10x Visium<br>(HER2ST→Wu2021, $\times 2.39$) | Gaussian NLL | 0.8454 | 3.044 | 4.543 | 0.5327 | 0.0203 |
| | SplitCP (Uniform) | 0.9263 | 3.662 | 4.149 | 0.4953 | – |
| | TISSUE (NM’24) | 0.8635 | 3.329 | 4.493 | **0.5642** | **0.1544** |
| | PA-ConST (Scale $\hat{s}$) | **0.9634** | 4.306 | 4.564 | 0.5551 | 0.0766 |
| | **PA-ConST (LocalCP)** | **0.9634** | 4.306 | 4.564 | 0.5280 | 0.0838 |
| Breast→CRC 10x Visium<br>(Wu2021→Valdeolivas, $\times 3.74$) | Gaussian NLL | 0.8335 | 2.612 | 3.948 | 0.5493 | $-0.1759$ |
| | SplitCP (Uniform) | 0.8572 | 2.662 | 3.675 | 0.6176 | – |
| | TISSUE (NM’24) | 0.9238 | 3.271 | 3.828 | 0.6366 | **0.3516** |
| | **PA-ConST (Scale $\hat{s}$)** | **0.9811** | 4.225 | 4.369 | **0.6527** | 0.2928 |
| | **PA-ConST (LocalCP)** | **0.9811** | 4.225 | 4.369 | 0.6284 | 0.3015 |

**Table S3: Single-fold computational profiling on an 8 GB NVIDIA RTX 4070 Laptop GPU across all four cohorts (1,000 HVGs, Phikon-v2).**

| Cohort | Pipeline Stage | Spots | Wall-Clock Time (s) | Peak GPU VRAM (MB) |
|---|---|---|---|---|
| HER2ST (Breast ST) | Train-Fold GMRF-EPS | 9,843 | 0.52 | 0.0 |
| | Module A Training (70 epochs) | 9,843 | 6.27 | 167.3 |
| | Module B+C OOD-EPS + LocalCP | 2,065 | 4.94 | 0.0 |
| | Baseline: Deep Ensemble (5×) | 9,843 | 26.30 | 175.3 |
| cSCC (Skin ST) | Train-Fold GMRF-EPS | 5,030 | 0.36 | 0.0 |
| | Module A Training (70 epochs) | 5,030 | 1.59 | 158.8 |
| | Module B+C OOD-EPS + LocalCP | 1,691 | 4.43 | 0.0 |
| | Baseline: Deep Ensemble (5×) | 5,030 | 7.07 | 158.9 |
| Wu2021 (Breast 10x Visium) | Train-Fold GMRF-EPS | 5,922 | 0.55 | 0.0 |
| | Module A Training (70 epochs) | 5,922 | 1.21 | 240.7 |
| | Module B+C OOD-EPS + LocalCP | 4,784 | 8.78 | 0.0 |
| | Baseline: Deep Ensemble (5×) | 5,922 | 4.59 | 248.5 |
| Valdeolivas2024 (CRC 10x Visium) | Train-Fold GMRF-EPS | 8,013 | 1.23 | 0.0 |
| | Module A Training (70 epochs) | 8,013 | 1.84 | 271.0 |
| | Module B+C OOD-EPS + LocalCP | 328 | 5.36 | 0.0 |
| | Baseline: Deep Ensemble (5×) | 8,013 | 6.36 | 280.5 |
